# Oscillome: A Unified Python Suite for Epoch-Isolated Quantification of Neuronal and Astrocytic Calcium Dynamics During Pharmacological Challenges

**DOI:** 10.64898/2026.12.10.773034

**Authors:** Gabriel Arisi

## Abstract

Simultaneous fluorescence imaging of neurons and astrocytes during bath pharmacological manipulations requires quantitative pipelines that resolve disparate cellular timescales—sub-second neuronal action-potential bursts, multi-second astrocytic Ca^2+^ transients, and minute-scale agonist-provoked depolarizations—within strictly bounded experimental epochs. Such multi-regime analyses are essential in studies of hippocampal CA1 and dentate gyrus (DG) hyperexcitability, where elevated spontaneous bursting, amplified somatic and dendritic **N**-methyl-D-aspartate (NMDA) responses, and delayed post-washout astrocytic Ca^2+^ waves jointly reshape circuit excitability. Existing toolkits excel either at large-scale somatic deconvolution or spatiotemporal microdomain discovery across continuous recordings, but frequently allow baseline estimation, smoothing, and event integration to bleed across drug-application boundaries or attenuate sustained receptor-mediated Ca^2+^ plateaus. Here we present **Oscillome** (v3.0), an open-source Python suite and interactive Streamlit web application for epoch-isolated quantification of multi-channel fluorescence recordings. Sharing a deterministic core engine across its browser interface, batch command-line utility, and Python API, Oscillome ingests memory-mapped OME-TIFF/BigTIFF stacks, ImageJ and TIFF spatial masks, interactive canvas Regions of Interest (ROIs), and extracted CSV trace tables. Within user-defined half-open time windows (`[start, end)`), Oscillome enforces strict boundary and missing-data gap isolation, computes an iteratively reweighted asymmetric rolling baseline (*F*_0_) in elapsed time, applies robust first-difference median-absolute-deviation 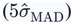 burst detection to neuronal channels, and extracts interpolated rise and half-decay kinetics from astrocytic transients. Crucially, sustained neuronal NMDA influxes are classified and integrated along a parallel raw-fluorescence valley-to-valley path that prevents rolling-baseline attenuation and supports reversible post-NMDA censoring alongside automated detector-saturation diagnostics.

## 1 Introduction

Genetically encoded and synthetic fluorescent Ca^2+^ indicators, spanning the GCaMP6 and ultrafast jGCaMP8 families, have made optical recording of multicellular neural circuits routine across acute brain slices, dissociated co-cultures, and intact preparations (Chen et al., 2013; Zhang et al., 2023). In cellular neurophysiology, dual-channel laser-scanning and widefield fluorescence experiments increasingly monitor neurons and neighboring astrocytes simultaneously to dissect tripartite synaptic modulation, gliotransmission, and pathophysiological network remodeling (Fellin et al., 2004; Khakh and Sofroniew, 2015; Bazargani and Attwell, 2016). A prototypical experimental paradigm is sequential bath pharmacology—comparing basal excitability (**Baseline**) against receptor agonist challenge (such as **N**-methyl-D-aspartate, NMDA) and subsequent recovery (**Washout**)—across vulnerable hippocampal subfields including CA1 and the dentate gyrus (DG) (**Figure 1A**). Following traumatic brain injury or epileptogenic insults, CA1 pyramidal layers and remodeled DG granule circuits exhibit elevated spontaneous Ca^2+^ bursting, heightened somatic and dendritic NMDA-receptor responsiveness amid weakened dentate gating, and delayed astrocytic Ca^2+^ waves during agonist washout whose gliotransmitter release drives extrasynaptic NMDA synchrony and seizure susceptibility (Fellin et al., 2004; Pitkänen and Immonen, 2014; Scharfman, 2019).

**FIGURE 1.**
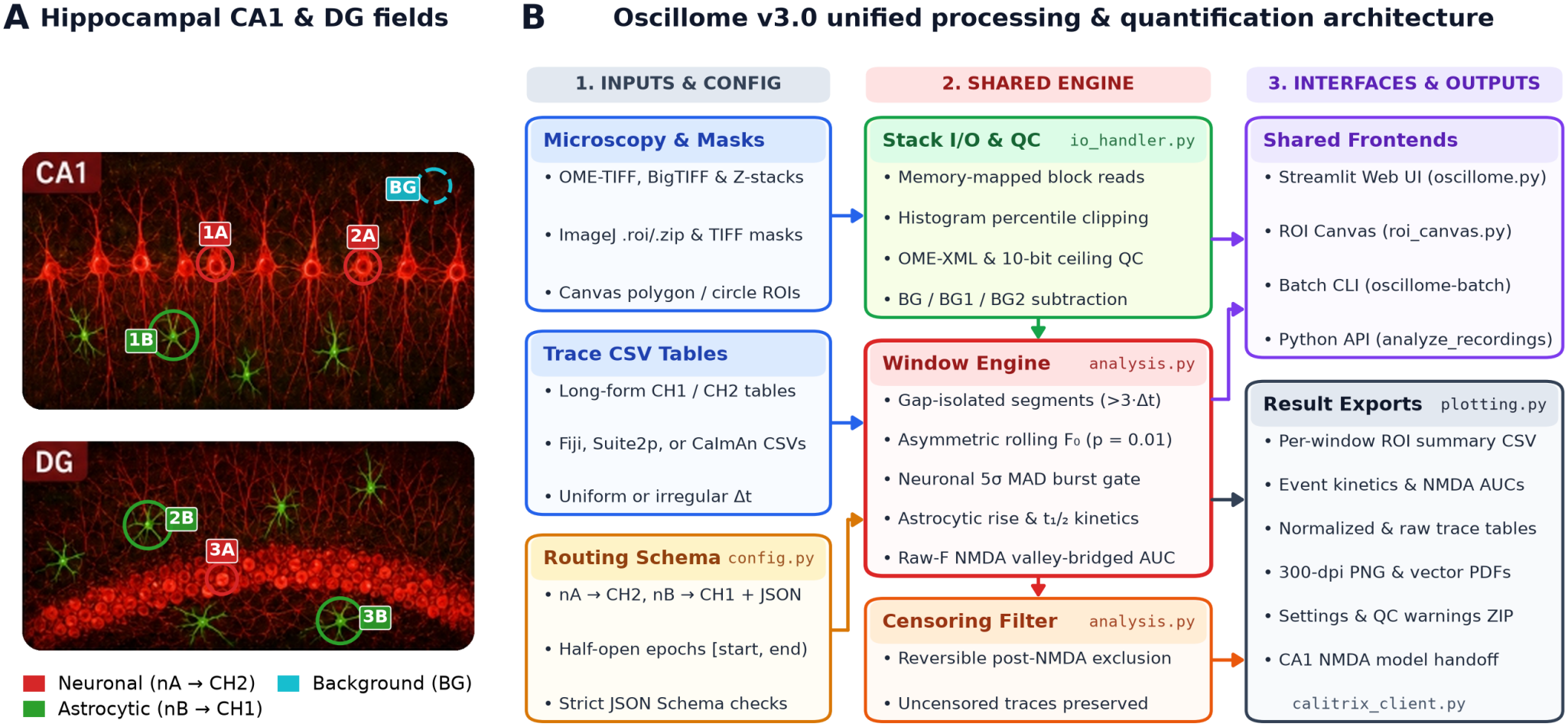
Hippocampal CA1 and dentate gyrus (DG) dual-channel ROI routing and unified Oscillome v3.0 architecture. **(A)** Dual-channel hippocampal fields from CA1 (top; red pyramidal cell layer with apical/basal dendrites and green stellate astrocytes) and DG (bottom; red granule cell layer and green molecular-layer/hilar astrocytes), illustrating declarative routing of neuronal ROIs (`1A–3A` → `CH2`, red), astrocytic territories (`1B–3B` → `CH1`, green), and a cell-free background reference (`BG`, cyan dashed contour). **(B)** Three-stage modular software architecture: **(1) Inputs & Config** ingests microscopy stacks, spatial masks, or extracted CSV traces under strict JSON Schema routing and `[start, end)` epoch rules (`config.py`); **(2) Shared Engine** performs disk-backed stack I/O and 10-bit ceiling/background QC (`io_handler.py`), gap-isolated window quantification (`analysis.py`), and reversible post-NMDA censoring; **(3) Interfaces & Outputs** exposes identical engine behavior across the Streamlit Web UI (`oscillome.py`, `roi_canvas.py`), batch CLI (`oscillome-batch`), and Python API, exporting archival CSV/ZIP/figure bundles (`plotting.py`) and CA1 NMDA biophysical model handoffs (`calitrix_client.py`).

Extracting biophysically faithful per-cell metrics from such multi-epoch recordings poses three signal-processing challenges that are poorly served by whole-recording correlation or single-regime peak detectors. First, neuronal and astrocytic Ca^2+^ signals occupy distinct kinetic regimes: neuronal bursts exhibit rapid upstrokes and sub-second refractory intervals, whereas somatic and territorial astrocytic Ca^2+^ transients evolve over seconds to tens of seconds (Bazargani and Attwell, 2016; Wang et al., 2019). Second, bath activation of high-permeability NMDA receptors triggers sustained, minute-scale Ca^2+^ plateaus—often superimposed with oscillatory ripples—that govern plasticity at physiological loads and delayed Ca^2+^ deregulation during excitotoxic stress (Randall and Thayer, 1992; Paoletti et al., 2013; Choi, 2020). Conventional rolling-window Δ*F* /*F*_0_ normalizers adapt upward into prolonged plateaus, artificially truncating the integrated Ca^2+^ load and fragmenting a single agonist-evoked influx into spurious peak counts. Moreover, intense NMDA-induced depolarization frequently silences or alters subsequent neuronal firing while triggering delayed post-washout astrocytic waves, requiring explicit analytical control over whether post-influx neuronal epochs are censored or exposed for inspection. Third, operational artifacts—including photomultiplier tube (PMT) bit-depth saturation during peak NMDA influx, perfusion dead-volume delays, and frame-drop gaps—must be audited per ROI and per epoch rather than masked by global preprocessing.

Open-source ecosystems currently address complementary stages of bioimage analysis. Fiji/ImageJ and Bio-Formats/OME-TIFF standardize microscopy metadata and manual Region of Interest (ROI) curation (Linkert et al., 2010; Schindelin et al., 2012), while Suite2p and CaImAn provide scalable motion registration, somatic segmentation, and spike deconvolution for neuronal populations (Pachitariu et al., 2016; Giovannucci et al., 2019). For astrocyte physiology, event-based frameworks including AQuA and AQuA2 quantify propagating spatiotemporal microdomain signals without fixed footprints (Wang et al., 2019; Mi et al., 2025), whereas regional and toolkit pipelines such as STARDUST and astroCaST extract regional time series or cluster astrocytic Ca^2+^ events across baseline and drug epochs (Reising et al., 2024; Wu et al., 2024). Nevertheless, experimentalists working with predefined cellular or compartment ROIs—drawn interactively on dual-channel confocal stacks (**Figure 1A**) or exported from Fiji, Suite2p, or CaImAn—lack a lightweight, unified engine that enforces strict epoch isolation while combining adaptive neuronal burst detection, astrocytic transient kinetics, and unattenuated NMDA influx integration.

To bridge this gap, we developed **Oscillome** (v3.0), a pure-Python software suite built around a shared, schema-validated quantification engine (https://github.com/gmarisi/oscillome; **Figure 1B**). Originating from dual-channel hippocampal neuron–astrocyte Ca^2+^ imaging on an Olympus FV3000 laser-scanning confocal microscope and generalized to any OME-TIFF, TIFF/ BigTIFF, or tabular CSV pipeline, Oscillome delivers deterministic, window-isolated measurements across an interactive Streamlit web application, a batch command-line interface (CLI), and a Python API.

## 2. Software Architecture and I/O Design

### 2.1 Modular Engine and Three-Frontend Parity

Oscillome is implemented in Python (≥ 3.11) atop the scientific Python stack—NumPy, SciPy, pandas, Matplotlib, Plotly, `tifffile`, and `roifile` (Virtanen et al., 2020)—deliberately avoiding compiled C++ extensions, GPU dependencies, or external job-queue services. As detailed in **Figure 1B**, the codebase is organized into three processing stages across seven focused modules. In **Stage 1**, `config.py` defines immutable, runtime-validated dataclasses (`AnalysisConfig`, `TimeWindow`, `DetectionSettings`, `PixelClipping`) backed by a machine-readable JSON Schema (`docs/config.schema.json`). In **Stage 2**, `io_handler.py` manages memory-mapped microscopy stack access, metadata extraction, mask rasterization, pixel clipping, and table validation, feeding `analysis.py`—a pure quantification engine with zero UI or plotting imports. In **Stage 3**, both the interactive Streamlit web application (`oscillome.py` paired with `roi_canvas.py`) and the headless batch CLI (`main.py`, installed as `oscillome-batch`) invoke the exact same `analyze_recordings` Python API entry point (**Figure 1B**), eliminating parameter drift between interactive tuning and batch cohort runs. `plotting.py` serializes channel-standardized figures and archival ZIP bundles, while `calitrix_client.py` provides a standard-library HTTP client that submits structured Oscillome handoff bundles to downstream biophysical compartment-fitting services (including CA1 pyramidal NMDA receptor models matching **Figure 1A**).

### 2.2 Disk-Backed Microscopy Ingestion and Declarative Routing

Time-lapse recordings across hippocampal subfields regularly span hundreds to thousands of multi-megapixel frames. Rather than loading full volumes into RAM, `io_handler.py` memory-maps uncompressed local TIFF/BigTIFF files directly and decodes compressed or uploaded stacks into temporary POSIX memory-mapped files via a single bounded worker (**Figure 1B**). Arbitrary axis orders (`YX`, `TYX`, `TCYX`, `CTYX`, `TZCYX`, `TCZYX`, multi-series OME-TIFFs, alternating-channel pages, and Z-stacks reduced via single-plane selection or max/ mean Z-projection) are normalized lazily. Frame timing, pixel spacing (*µ*m), significant bit depth, and objective/PMT attributes are read automatically from OME-XML or ImageJ headers (Linkert et al., 2010; Schindelin et al., 2012). When channel-wise percentile clipping is enabled prior to projection and ROI extraction, exact percentiles are computed in constant memory for 8/16-bit integer stacks via streaming histograms and via a disk-backed scratch buffer for floating-point data.

Spatial footprints—spanning pyramidal or granule cell somata, dendritic strata, and stellate astrocytic arbors (**Figure 1A**)—can be drawn as polygons, freehand regions, or circles on frame, mean, max, or standard-deviation projections in the web canvas (which transmits ≤ 880 × 600 px display backgrounds while preserving full-resolution coordinates), or imported from binary/labeled TIFF masks (`--label-map`) and ImageJ `.roi`/`.zip` sets. Upstream motion-registered traces from Fiji, Suite2p, or CaImAn (Schindelin et al., 2012; Pachitariu et al., 2016; Giovannucci et al., 2019) enter directly as long-form CSV tables.

Biological routing is declarative and deterministic (**Figure 1A, B**). By default, ROI labels matching `[1-9][0-9]*A` route to `CH2` (**Neuronal**) and `[1-9][0-9]*B` route to `CH1` (**Astrocytic**) without an upper numeric limit; users may remap channels (`channel_cell_types`) or supply arbitrary JSON overrides (`roi_channels`, e.g., `{“CA1-DEND-1”: “CH2”}`). Missing or nonfinite data on an ROI’s assigned channel never trigger silent fallback to the opposite channel. Optional shared (`BG`) or channel-specific (`BG1`/`BG2`) background ROIs (**Figure 1A**) are subtracted per window median (default) or per frame, while pixels reaching the detector ceiling (default 10-bit `1023.0`, auto-populated from OME `SignificantBits`) are audited frame-by-frame to flag peak compression.

## 3 Quantification Algorithms and Validation

### 3.1 Epoch Isolation and Asymmetric Rolling Baseline

Pharmacological protocols partition a recording into non-overlapping, ordered time windows *W*_*k*_ = [*t*_start,*k*_, *t*_end,*k*_), initialized in the interface to `Baseline [0, 150) s`, `NMDA [150, 450) s`, and `Washout [450, 600) s`. Oscillome evaluates every `(recording, ROI, window)` tuple independently: samples at window endpoints are retained solely as local valley context, detected peaks are assigned strictly via *t*_peak_ ∈ [*t*_start,*k*_, *t*_end,*k*_), and missing values or sampling intervals exceeding 3 × median(Δ*t*) (`max_gap_factor = 3.0`) cleave the trace into disjoint valid segments (**Figure 2A**). Consequently, no smoothing kernel, rolling baseline, peak prominence search, or numerical integral ever crosses an experimental epoch boundary or bridges an acquisition dropout. Segments containing fewer than three valid samples are excluded from exposure denominators (`observed_duration_s`), ensuring that event frequencies accurately reflect observed recording time.

**FIGURE 2.**
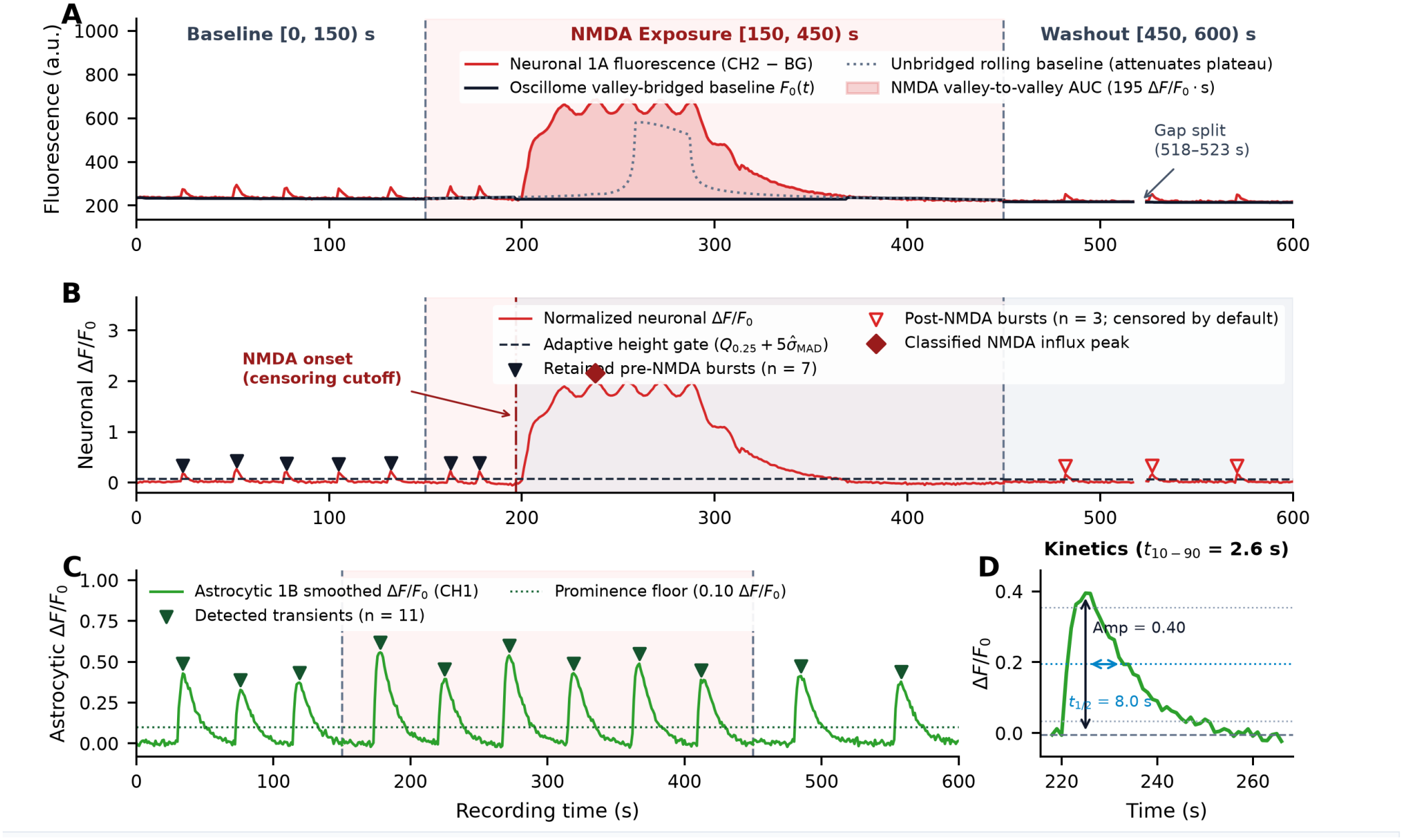
Epoch-isolated baseline estimation, adaptive burst detection, and dual-path NMDA integration computed by Oscillome. **(A)** Background-subtracted neuronal trace (`1A`, `CH2`, red) across half-open `Baseline [0, 150) s`, `NMDA [150, 450) s`, and `Washout [450, 600) s` windows, including a 6-s missing-data gap (`518–523 s`) that splits Washout into isolated segments. Whereas an unbridged rolling estimator adapts upward into the sustained plateau (dotted slate curve), Oscillome detects the influx on raw fluorescence and bridges *F*_0_(*t*) across the local valleys (solid black line), preserving the full valley-to-valley integral (195 Δ*F* /*F*_0_ ⋅ s, shaded). **(B)** Normalized neuronal Δ*F* /*F*_0_ trace showing per-segment adaptive height gates 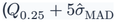 dashed line), retained pre-NMDA fast bursts (filled triangles, *n* = 7), classified NMDA peak (diamond), and post-NMDA bursts (open triangles, *n* = 3) censored by default after influx onset (dash-dotted cutoff) but recoverable via `post_nmda_exclusion=False`. **(C)** Simultaneous astrocytic trace (`1B`, `CH1`, green; 0.5 s rolling mean) with 11 detected Ca^2+^ transients across the three epochs. **(D)** Single-transient kinetic decomposition illustrating excursion amplitude above the higher bounding valley, interpolated 10–90% rise time (*t*_10–90_ = 2.6 s), and peak-to-50% half-decay time (*t*_1/2_ = 8.0 s).

Within each valid segment (*t*_*i*_, *F*_*i*_), slow photobleaching and thermal drift are estimated in actual elapsed seconds rather than sample indices—accommodating irregular timestamps—via an iteratively reweighted asymmetric centered rolling baseline inspired by asymmetric least-squares smoothing (Eilers, 2003). Initialized at the centered rolling 10th percentile over `baseline_window_s` (120 s default), the baseline 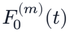 is updated over *M* = 8 iterations using asymmetric weights 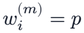 when 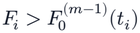 and 1 − *p* otherwise, with default asymmetry *p* = 0.01:

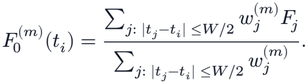

Because positive excursions carry 99-fold lower weight than baseline troughs, transient bursts and astrocytic elevations do not pull *F*_0_(*t*) upward, yielding normalized fluorescence Δ*F* /*F*_0_ = (*F* − *F*_0_)/*F*_0_ . Nonpositive baselines ( *F*_0_ ≤ 10^−8^) raise explicit quality-control warnings rather than undergoing silent clamping.

### 3.2 Adaptive Burst and Astrocytic Kinetic Quantification

To accommodate cell-to-cell and soma-to-dendrite variability in indicator expression and optical shot noise without manual per-ROI threshold tuning, neuronal burst detection employs a robust per-segment noise estimator (**Figure 2B**). First-differencing removes residual low-frequency drift, and the sample noise standard deviation under independent Gaussian noise is estimated from the scaled median absolute deviation (MAD) when *N* ≥ 20:

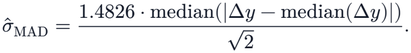

Candidate peaks on the neuronal Δ*F*/*F*_0_ signal must satisfy both an adaptive topographic prominence threshold 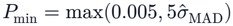 and a minimum height gate anchored to the segment’s quieter lower quartile,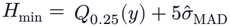, preventing broad hyperexcitable bursts from inflating a whole-window median and masking smaller preceding events. Accepted peaks are selected greedily in descending prominence order subject to a minimum refractory separation enforced in true seconds (0.5 s neuronal; 2.0 s astrocytic). Astrocytic traces undergo 0.5 s centered rolling-mean smoothing and 0.10 Δ*F* /*F*_0_ prominence detection (**Figure 2C**). Neighboring events partition intervening minima so valley-to-valley bounds never overlap. Excursion amplitude is measured relative to the higher bounding valley (max(*y*_left_, *y*_right_)), separating phasic amplitude from tonic baseline offsets, while astrocytic 10– 90% rise time (*t*_10–90_) and peak-to-50% half-decay time (*t*_1/2_) are resolved via sub-frame linear interpolation (**Figure 2D**). Events whose bounding valleys touch a window or gap edge remain counted in frequency denominators, whereas incomplete durations or edge-dependent kinetics are conservatively left blank (`boundary_censored = True`).

### 3.3 Dual-Path NMDA Integration, Censoring, and Cohort Verification

Sustained bath-applied NMDA responses across CA1 pyramidal and DG granule neurons violate the timescale assumptions of rolling baseline estimators (**Figure 2A**, dotted curve). Oscillome therefore restricts NMDA classification to user-checked `nmda_exposed` neuronal windows and evaluates a parallel 2-s rolling-median raw-fluorescence path (`detect_nmda`) without imposing a peak-prominence fall gate, allowing ongoing plateaus at window termination to be captured as right-censored candidates. Selecting chronologically the first qualifying influx—not the final peak—the detector requires at least a 10% fractional rise above the latest pre-rise minimum within a 120 s lookback (`nmda_min_amplitude = 0.10`) and sustained elevation above 10% of excursion for ≥ 60 s (`nmda_min_duration_s = 60.0`). Recovery is identified up to 380 s after onset (`nmda_max_duration_s`) when fluorescence returns within 5% of excursion above the pre-rise baseline for at least 5 s. Across [*t*_left_, *t*_right_], Oscillome bridges the local baseline *F*_0_(*t*), merges superimposed plateau ripples into a single agonist response, and integrates three trapezoidal metrics: full raw integral (`nmda_provoked_auc`, a.u. × s), baseline-subtracted raw integral (`nmda_auc_above_baseline`), and normalized influx load (`nmda_auc_dff_s`,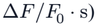).

Crucially, `quantify_windows` completes stateless quantification across every epoch before `apply_post_nmda_censoring` optionally derives a censored report (`post_nmda_exclusion = True` by default; **Figure 1B**). We verified this pipeline on a synthetic 10-bit dual-channel OME-TIFF and multi-ROI neuron–astrocyte cohort (*n* = 8 neuronal ROIs `1A–8A`, *n* = 6 astrocytic ROIs `1B–6B`; 600 s at 1 Hz) incorporating perfusion dead-volume delays, a missing-data dropout, PMT saturation, and an unrecovered plateau (**Figure 3**). Basal neuronal burst rate averaged 2.05 ± 0.33 min ^−1^ (mean ± SD). Under default post-NMDA censoring, pre-onset bursts occurring prior to NMDA influx onset were preserved with an exact pre-valley exposure denominator (1.56 ± 0.86 min ^−1^), whereas `Washout` neuronal summaries were marked `excluded_post_nmda` so post-depolarization silencing could not bias basal comparisons (**Figure 3A**). Disabling `post_nmda_exclusion` immediately exposed post-washout neuronal recovery bursting (1.41 ± 0.64 min ^−1^) without re-extracting traces. Concurrently, astrocytic territories remained uncensored across all windows, capturing both agonist-associated transient elevation from 1.00 ± 0.22 min^−1^ (`Baseline`) to 1.40 ± 0.28 min^−1^ (`NMDA`; *t*_10–90_ = 2.58 s, *t*_1/2_ = 8.92 s) and sustained post-washout astrocytic signaling ( 0.87 ± 0.30 min^−1^; **Figure 3B**). Complete neuronal NMDA integrals (`1A– 5A`) spanned 177.4–239.5 Δ*F*/*F*_0_ ⋅ s, while detector-saturated cells (`6A–7A`) and the boundary-truncated plateau (`8A`) were flagged automatically via `frames_with_ceiling` and `nmda_auc_censored` (**Figure 3C**). Correctness across OME-TIFF axis permutations, clipping histograms, gap splitting, and censoring invariants is verified continuously by an automated `pytest` suite across seven test modules.

**FIGURE 3.**
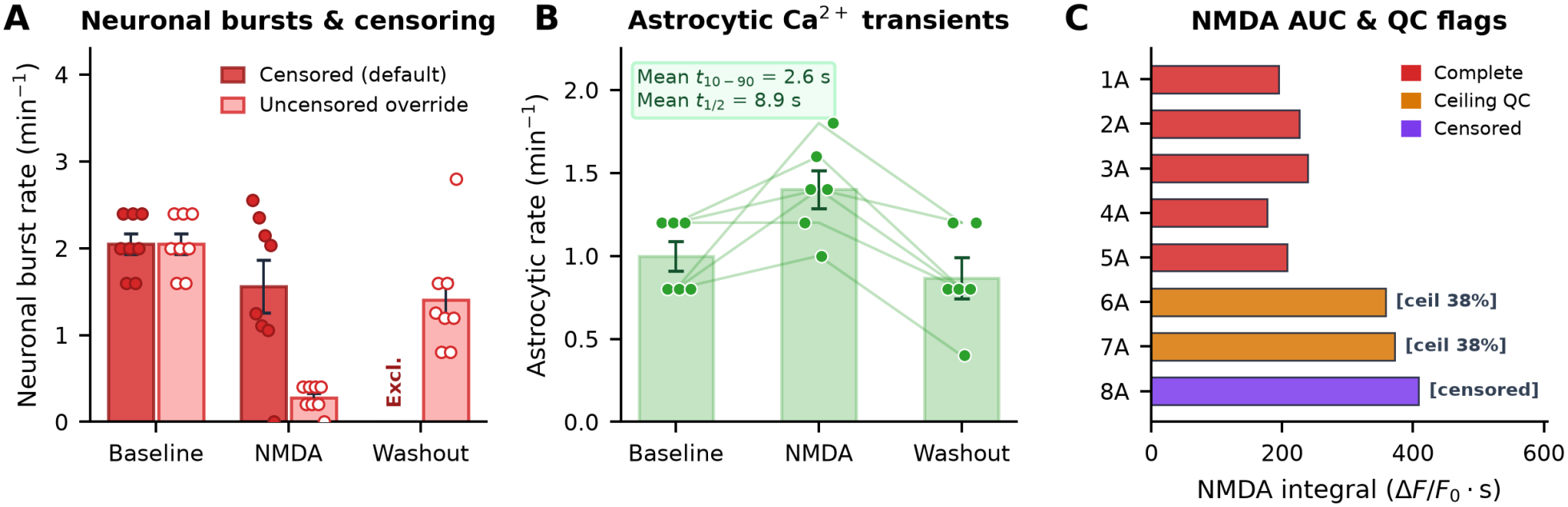
Multi-ROI cohort quantification, reversible post-NMDA censoring, and automated quality-control diagnostics. Simulated dual-channel recording (*n* = 8 neuronal ROIs `1A–8A`, *n* = 6 astrocytic ROIs `1B–6B`; bars denote mean ± SEM) analyzed via `analyze_recordings`. **(A)** Neuronal fast burst frequency across epochs. Default post-NMDA censoring (dark red) restricts the `NMDA` rate denominator to the pre-influx interval (1.56 ± 0.30 min^−1^, mean ± SEM; SD = 0.86) and marks `Washout` as `excluded_post_nmda` (`Excl.`), whereas setting `post_nmda_exclusion=False` (light pink) exposes post-washout recovery bursting (1.41 ± 0.23 min^−1^). **(B)** Astrocytic Ca^2+^ transient rates increase during `NMDA` bath exposure (1.40 ± 0.11 min^−1^) relative to `Baseline` (1.00 ± 0.09 min^−1^) and persist during `Washout` (0.87 ± 0.12 min^−1^), with consistent rise and half-decay kinetics. **(C)** Per-neuron normalized NMDA influx integrals (`nmda_auc_dff_s`), distinguishing complete responses (`1A–5A`, red), automated 10-bit PMT saturation warnings (`6A–7A`, amber, 38% pixels at ceiling `1023`), and boundary-censored partial integration (`8A`, purple, `nmda_auc_censored=True`).

Oscillome addresses a recurring methodological blind spot in cellular neurophysiology: quantifying rapid neuronal bursting, slower astrocytic Ca^2+^ transients, and sustained agonist-evoked Ca^2+^ plateaus within strictly isolated experimental epochs while preserving full provenance across interactive and batch workflows (**Figure 1B**). In hippocampal hyperexcitability and post-traumatic epileptogenesis studies across CA1 and DG (**Figure 1A**), separating somatic versus dendritic NMDA-evoked Ca^2+^ loads from basal hyperexcitable bursting—and tracking delayed astrocytic Ca^2+^ waves after NMDA washout that promote gliotransmission and network synchrony (Fellin et al., 2004; Pitkänen and Immonen, 2014; Scharfman, 2019)—requires independent per-window baselines and reversible post-agonist censoring. Rather than replacing upstream registration and segmentation suites such as Suite2p and CaImAn (Pachitariu et al., 2016; Giovannucci et al., 2019) or spatial event-propagation platforms such as AQuA, AQuA2, STARDUST, and astroCaST (Wang et al., 2019; Reising et al., 2024; Wu et al., 2024; Mi et al., 2025), Oscillome operates as a zero-compile quantification layer directly atop OME-TIFF stacks, Fiji/ImageJ ROI sets, or extracted CSV trace tables.

Several deliberate scope boundaries guide experimental deployment. First, Oscillome does not perform rigid/non-rigid motion correction, automated cell segmentation, or spike deconvolution; slices or co-cultures exhibiting mechanical perfusion drift should be registered upstream in Fiji, Suite2p, or CaImAn prior to mask extraction or trace import. Second, while the first-difference MAD gate 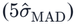 adapts robustly to stationary Gaussian noise, correlated background fluctuations or dense tonic firing can elevate 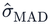, warranting inspection of exported `detection_prominence_dff` and `noise_sigma_dff` diagnostics. Third, `nmda_exposed` never infers drug application autonomously from fluorescence and should be calibrated alongside fractional-rise (`0.10`) and sustained-duration (`60 s`) thresholds against manually annotated recordings. Finally, quantitative benchmarking of Oscillome against STARDUST on paired experimental astrocyte recordings remains planned future work. By uniting strict epoch isolation, dual-path baseline and NMDA integration, reversible censoring, and ceiling quality control, Oscillome provides cellular neuroscientists with a transparent foundation for multi-epoch fluorescence analysis.

## Back Matter and Declarations

### Data and Software Availability Statement

Oscillome source code, JSON configuration schemas, user and algorithm documentation, and automated unit tests are freely available at https://github.com/gmarisi/oscillome.

### Author Contributions

GA conceived the software architecture, designed and validated the window-isolated quantification and NMDA censoring algorithms, implemented the Oscillome Python suite, and wrote the manuscript.

## References

Bazargani, N., and Attwell, D. (2016). Astrocyte calcium signaling: the third wave. Nat. Neurosci. 19, 182–189. doi:10.1038/nn.4201

Chen, T.-W., Wardill, T. J., Sun, Y., Pulver, S. R., Renninger, S. L., Baohan, A., et al. (2013). Ultrasensitive fluorescent proteins for imaging neuronal activity. Nature 499, 295–300. doi:10.1038/nature12354

Choi, D. W. (2020). Excitotoxicity: still hammering the ischemic brain in 2020. Front. Neurosci. 14, 579953. doi:10.3389/fnins.2020.579953

Eilers, P. H. C. (2003). A perfect smoother. Anal. Chem. 75, 3631–3636. doi:10.1021/ac034173t

Fellin, T., Pascual, O., Gobbo, S., Pozzan, T., Haydon, P. G., and Carmignoto, G. (2004). Neuronal synchrony mediated by astrocytic glutamate through activation of extrasynaptic NMDA receptors. Neuron 43, 729–743. doi:10.1016/j.neuron.2004.08.011

Giovannucci, A., Friedrich, J., Gunn, P., Kalfon, J., Brown, B. L., Koay, S. A., et al. (2019). CaImAn an open source tool for scalable calcium imaging data analysis. eLife 8, e38173. doi:10.7554/eLife.38173

Khakh, B. S., and Sofroniew, M. V. (2015). Diversity of astrocyte functions and phenotypes in neural circuits. Nat. Neurosci. 18, 942–952. doi:10.1038/nn.4043

Linkert, M., Rueden, C. T., Allan, C., Burel, J.-M., Moore, W., Patterson, A. J., et al. (2010). Metadata matters: access to image data in the real world. J. Cell Biol. 189, 777–782. doi:10.1083/jcb.201004104

Mi, X., Chen, A. B., Duarte, D., Carey, E. M., Taylor, C. R., Braaker, P. N., et al. (2025). Fast, accurate, and versatile data analysis platform for the quantification of molecular spatiotemporal signals. Cell 188, 2794–2809.e21. doi:10.1016/j.cell.2025.03.012

Pachitariu, M., Stringer, C., Dipoppa, M., Schröder, S., Rossi, L. F., Dalgleish, H. W. P., et al. (2016). Suite2p: beyond 10,000 neurons with standard two-photon microscopy. bioRxiv [Preprint]. doi:10.1101/061507

Paoletti, P., Bellone, C., and Zhou, Q. (2013). NMDA receptor subunit diversity: impact on receptor properties, synaptic plasticity and disease. Nat. Rev. Neurosci. 14, 383–400. doi:10.1038/nrn3504

Pitkänen, A., and Immonen, R. J. (2014). Epilepsy related to traumatic brain injury. Neurotherapeutics 11, 286–296. doi:10.1007/s13311-014-0260-7

Randall, R. D., and Thayer, S. A. (1992). Glutamate-induced calcium transient triggers delayed calcium overload and neurotoxicity in rat hippocampal neurons. J. Neurosci. 12, 1882–1895. doi:10.1523/JNEUROSCI.12-05-01882.1992

Reising, J. P., Gonzalez-Sanchez, A. C., Samara, A. A., and Herlenius, E. (2024). Astrocytic Calcium Signaling Toolkit (astroCaST): efficient analysis of dynamic astrocytic calcium events. Front. Cell. Neurosci. 18, 1408607. doi:10.3389/fncel.2024.1408607

Scharfman, H. E. (2019). The dentate gyrus and temporal lobe epilepsy: an “exciting” era. Epilepsy Curr. 19, 249–255. doi:10.1177/1535759719855952

Schindelin, J., Arganda-Carreras, I., Frise, E., Kaynig, V., Longair, M., Pietzsch, T., et al. (2012). Fiji: an open-source platform for biological-image analysis. Nat. Methods 9, 676–682. doi:10.1038/nmeth.2019

Virtanen, P., Gommers, R., Oliphant, T. E., Haberland, M., Reddy, T., Cournapeau, D., et al. (2020). SciPy 1.0: fundamental algorithms for scientific computing in Python. Nat. Methods 17, 261–272. doi:10.1038/s41592-019-0686-2

Wang, Y., DelRosso, N. V., Vaidyanathan, T. V., Cahill, M. K., Reitman, M. E., Pittolo, S., et al. (2019). Accurate quantification of astrocyte and neurotransmitter fluorescence dynamics for single-cell and population-level physiology. Nat. Neurosci. 22, 1936–1944. doi:10.1038/s41593-019-0492-2

Wu, Y., Dai, Y., Lefton, K. B., Holy, T. E., and Papouin, T. (2024). STARDUST: a pipeline for the unbiased analysis of astrocyte regional calcium dynamics. STAR Protoc. 5, 103305. doi:10.1016/j.xpro.2024.103305

Zhang, Y., Rózsa, M., Liang, Y., Bushey, D., Wei, Z., Zheng, J., et al. (2023). Fast and sensitive GCaMP calcium indicators for imaging neural populations. Nature 615, 884–891. doi:10.1038/s41586-023-05828-9

